# Microbial Hub Taxa Increase Soybean Plant Growth and *Bradyrhizobium* Activity Under Low-Moisture Conditions

**DOI:** 10.64898/2026.12.17.774913

**Authors:** Reid Longley, Aretha Fiebig, Zachary A. Noel, Timothy J. Martin, Aaron J. Robinson, Martin I. Chilvers, Sean Crosson, Patrick S.G. Chain, Gregory Bonito

## Abstract

Advances have been made in understanding the role of the microbiome in plant holobiont drought responses. Highly connected hub taxa are hypothesized to be important in structuring microbiome-wide responses to perturbation. To determine whether hub taxa impact the response of soybean holobionts to drought, we inoculated soybean grown in nonsterilized field soil with a community of five hub taxa prior to exposing seedlings to drought. Inoculation increased soybean growth throughout the drought, and this impact was modulated in part by increased *Bradyrhizobium* (not a hub) and nodule activity. Inoculation increased connectivity of *Caulobacter*, *Streptomyces*, and *Humicola* hubs in microbial networks indicating microbiome restructuring. Further, *Caulobacter* sp. RL271 and *Streptomyces* sp. RL170 promoted the growth of Bradyrhizobium in interaction assays, providing evidence of interactions. This work demonstrates that hub taxa impact holobiont-wide drought responses, paving the way for mechanistic studies to characterize the roles of hub taxa in structuring microbiome-wide responses.

## Introduction

Fungi and bacteria have long been known to colonize and interact with plants in diverse manners ranging from pathogenic to mutualistic. The colonization of plants by diverse microbial communities creates a plant holobiont in which a plant’s functioning is extended by its associated microbiome^1–3^. In particular, plant roots are colonized by a highly diverse microbiota which includes those beneficial to plant functioning through protection from pathogens, through nutrient acquisition and processing, and by increasing host resilience to abiotic stressors^4–7^. Beneficial interactions include well-characterized nutritional symbioses for acquiring crucial nitrogen and phosphorus between legumes and rhizobia, as well as interactions between the majority of land plants and arbuscular mycorrhizal fungi. In addition to direct mutualisms, microbes may impact plant health via intermicrobial interactions that alter the activity and functions of other microbial taxa. For example, interactions between phosphorus solubilizing bacteria and filamentous fungi can increase phosphorus acquisition by plants^8^. Other bacteria are known to inhibit the growth of fungal pathogens^9,10^. The inoculation of soybean seeds with a single strain of *Bacillus cereus* was shown to alter the abundance of the *Cytophaga-Flavobacterium* group via intermicrobial interactions in roots, even in cases where *B. cereus* did not persist^11,12^.The function of intermicrobial interactions in plant holobionts requires further study, but is predicted to be dynamic and responsive to plant physiological stress^13^.

Dissecting complex intermicrobial interaction dynamics and functions within root microbiomes is challenging. Correlation-based network analysis provides a statistically robust approach for generating hypotheses related to key intermicrobial interactions that can be experimentally tested^14^. For instance, highly connected “hub” taxa which co-occur with a large number of taxa in the microbiome, inter-connecting key modules of microbial networks, can be identified. A small number of hub taxa may be important in structuring microbial communities, but the roles of microbial hub taxa in complex microbiomes are rarely experimentally validated^15^. One method to experimentally validate the activity of plant-associated hub microbes is to inoculate seeds, seedlings, or soils with individual isolates or defined communities and assess how treatments impact microbial communities or plant performance^16^. An early establishment capitalizes on the ecological concept of “priority effects” where the order of arrival of organisms impacts community development by altering the environmental niche, and/or influencing (promoting or inhibiting) the colonization of additional microbes^17^. More broadly, defined communities provide a tool for assessing microbiome impacts on plant growth and resilience to abiotic stressors^18–20^.

A holistic understanding of the contribution of the microbiome to plant survival during drought is becoming crucial, as drought conditions have become globally more frequent and severe, including in agricultural regions^21^. Many root-associated microbes are known to impact plant survival during drought stress, particularly arbuscular mycorrhizal fungi, which directly transport water to plant roots, as well as *Streptomyces* and other bacterial taxa that enhance plant drought resilience through the production of plant hormones^22–24^. In soybean (*Glycine max*), severe drought can be particularly damaging to yields due to a reduction in nodule numbers, and nitrogen fixation activity caused by nodule senescence^25,26^. However, co-inoculation with arbuscular mycorrhizal fungi has been shown to increase nitrogen fixation in periods of drought, indicating a potential benefit of intermicrobial interactions to the plant host^27^.

We utilized network analyses from amplicon sequencing data to identify highly connected root endosphere microbial OTUs, or hub taxa, from soybeans grown in drought-resilient no-till agricultural soils. 16S and ITS sequences of hub OTUs were then matched to those of a culture collection of fungi and bacteria isolated from soybean plants grown in the same location^47^. Isolates representing five hub OTUs present in the culture collection were inoculated onto soybeans prior to exposing seedlings to low-moisture conditions. The hub taxa in this defined community included two fungi: *Humicola* sp. and *Gibellulopsis* sp., and three bacteria (*Streptomyces* sp., *Massili*a sp., and *Caulobacter* sp.). These taxa were selected purely based on their status as hubs, without characterization of plant growth promoting traits. We assess how hub taxa impact soybean biomass, nodulation, metabolism, and the structure of the soybean root microbiome. Together, this research presents a multi-omic assessment of the roles of hub microbial taxa in soybean drought responses and identifies novel roles of key intermicrobial interactions in drought tolerance and microbiome assembly.

## Results

### Microbial Inoculation Impacts Plant Phenotypes

Hub taxa were identified from co-occurrence bacterial-fungal networks created from amplicon sequencing data of soybean roots grown under drought resilient no-till conditions (Figure 1A)^28^. We selected five taxa for plant inoculations prior to a drought stress experiment based on >99% 16S/ITS sequence similarity to culture collection representatives (Figure 1B-C). The five hub taxa were identified as hubs based on being in the top 10% of degree and betweenness centrality of root microbial networks. *Streptomyces* sp. RL170 had the highest degree while *Gibellulopsis* sp. RL269 had the highest betweenness centrality. However, all taxa were similar across the metrics (Table S1). The experimental defined community inoculations were established by adding clay beads colonized with hub isolates to pots containing a non-sterile field soil-sand (75% sand, 25% soil) mixture used to grow soybeans (Figure 1D). Control treatments were established utilizing the same methods, but microbes were first killed by heating colonized beads to 200°C for 2 hours. Experimental or control beads were placed directly below the planted seed. During this experiment plants were sampled five times, referred to as T1-T5. Plants were watered to field capacity until the VC (unifoliate leaves unfolded) growth stage when initial sampling occurred (T1). Following T1 sampling, watering was then reduced to 50% of field capacity for the drought stress experiment (sampling points T2-T4) representing growth stages between approximately V1 and V2/V3 (one, two, or three trifoliate leaves). Following T4 sampling, watering was increased to field capacity during the recovery period prior to T5 sampling at the V3 growth stage.

**Figure 1:**
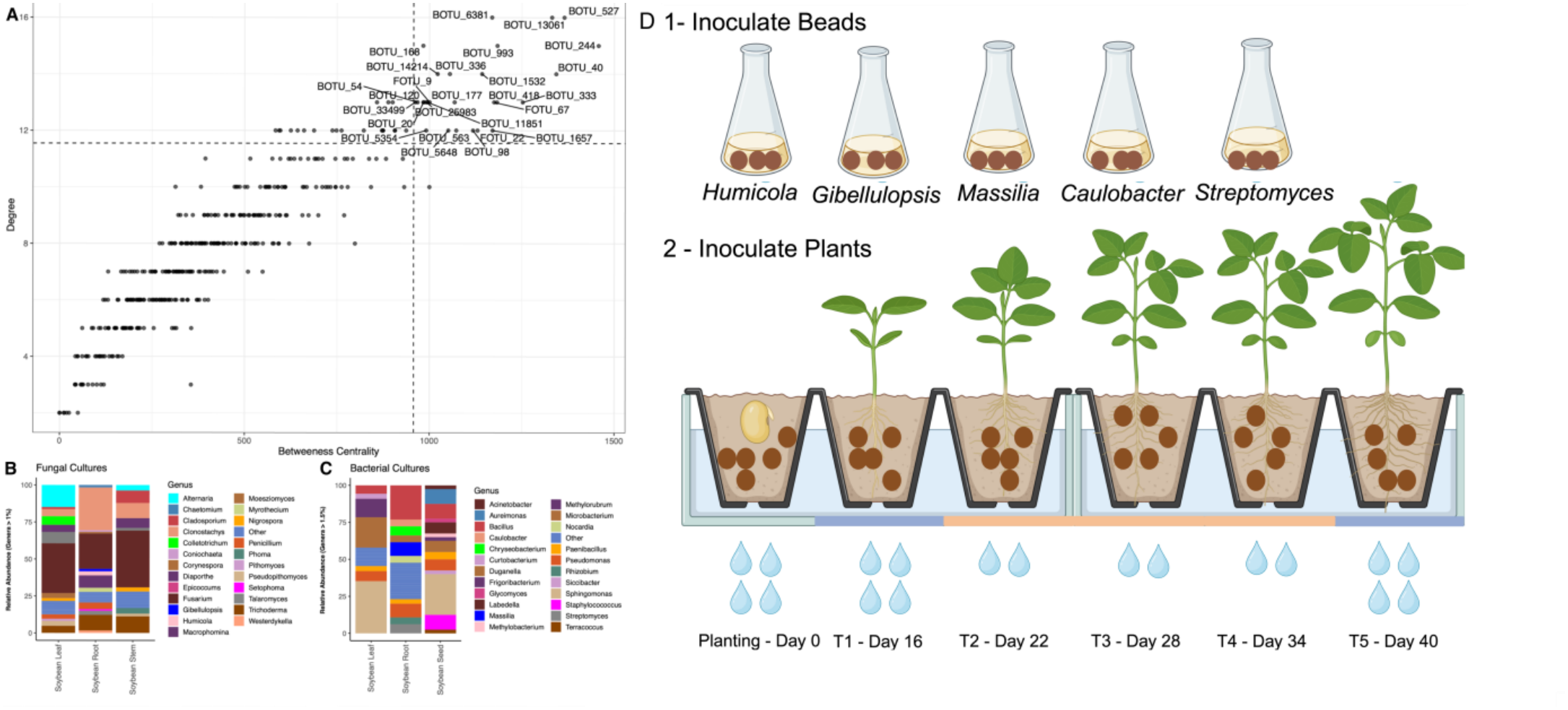
Inoculation of soybean plants with identified hub taxa. **a** Hub taxa were identified by being in the top 10% of network measures of degree and betweenness centrality. **b,** *Streptomyces*, *Massilia,* and *Caulobacter* bacterial hubs were selected based on matches in a soybean-associated bacterial culture collection. **c,** *Humicola* and *Gibellulopsis* fungal hubs were identified based on matches in a soybean-associated fungal culture collection. ITS and 16S GenBank accessions, best taxonomic matches, and hub information are available in Table S1. **d,** Conceptual scheme for experiments. Expanded clay beads colonized by hub taxa or control beads with heat-killed microbes were placed directly below soybean seeds. Drought experiments were carried out by reducing watering after T1 sampling to 50% of field capacity followed by a recovery period at T5.

Inoculation with this hub taxa consortium consistently increased plant aboveground biomass and area regardless of sampling point and drought status, but the significance of these differences was variable (Figure 2A, B). Aboveground biomass was significantly different between control and inoculated plants throughout the experiment, until the final sampling point (Figure 2A, B). Over the course of these experiments, the Phi2 measurement of photosynthesis, representing the proportion of incoming light captured for photosynthesis, was generally higher in the experimental treatment compared to control treatment while the complimentary measurement of PhiNPQ which represents the proportion of incoming light which is non-photochemically quenched was higher in control plants (Figure 2C, D). However, differences in these measurements varied by day and were generally not significant within an individual day (Supplementary Figure 1). Inoculation impacts on root phenotypes were inconsistent compared to aboveground phenotypes (Figure 2E, F, G). Inoculated plants showed an increase in the number of nodules on the tap root, but this difference was only significant at T2 (Figure 2H).

**Figure 2:**
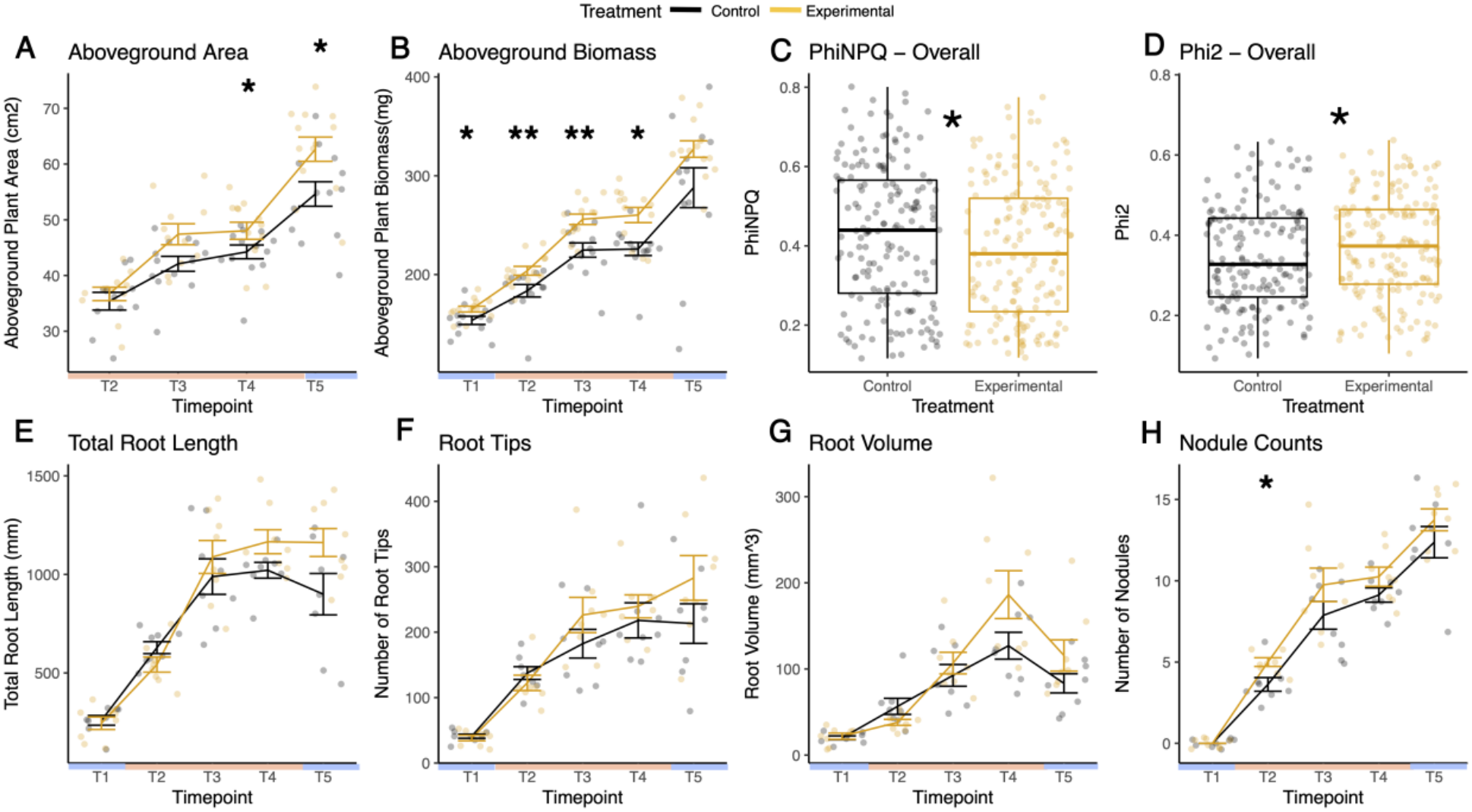
Inoculation impacts aboveground plant phenotypes. Inoculated samples are colored as yellow and control samples are black. In line plots (**a,b,e,f,g,h)** the line passes through the mean for a treatment at that timepoint and the whiskers represent +/-one standard error (SE) around the mean. In box plots (**c,d**) the center line represents the median and the edges of the box represent the 25th and 75th percentiles while the whiskers represent the maximum and minimum. * indicates significance (wilcox adjusted p value < 0.05) **a,** Aboveground area of inoculated and control plants **b,** dry biomass of inoculated and control plants **c,** PhiNPQ (non-photochemical quenching) photosynthesis measurement of control and inoculated plants **d,** Phi2 (proportion of incoming light used by photosystem II) photosynthesis measurement of control and inoculated plants **e**, total root length of inoculated and control plants at the five sampling points **f,** Root branching of inoculated and control plants as measured by numbers of root tips **g**, root volume of control and inoculated plants **h,** nodules counted on root systems at the five sampling points. The bar below the plots represents well-watered vs drought conditions for each sampling point with well-watered conditions represented by a blue bar and drought conditions represented by an orange bar.

### Microbial Inoculation Impacts Plant Gene Expression

We isolated total RNA from soybean roots and assessed plant gene expression responses to defined community inoculations by RNA sequencing. Differential expression was assessed by comparing experimental versus control treatments within each timepoint. Hub taxa inoculation impacted plant gene expression throughout the experiment with the most substantial impacts during early drought sampling (T2 and T3) (Figure 3A, Supplementary Figure 2). Differential expression analysis revealed 6,857 differentially expressed genes between control and inoculated plants across all timepoints. Among these genes, 4,850 were upregulated in the inoculated treatment and 2,007 in the control treatment (Table S2). Among inoculated plants, there was a greater number of shared differentially expressed genes between multiple timepoints compared to control plants where most differential expression only occurred in a single timepoint (Supplementary Figure 2B, C).

**Figure 3:**
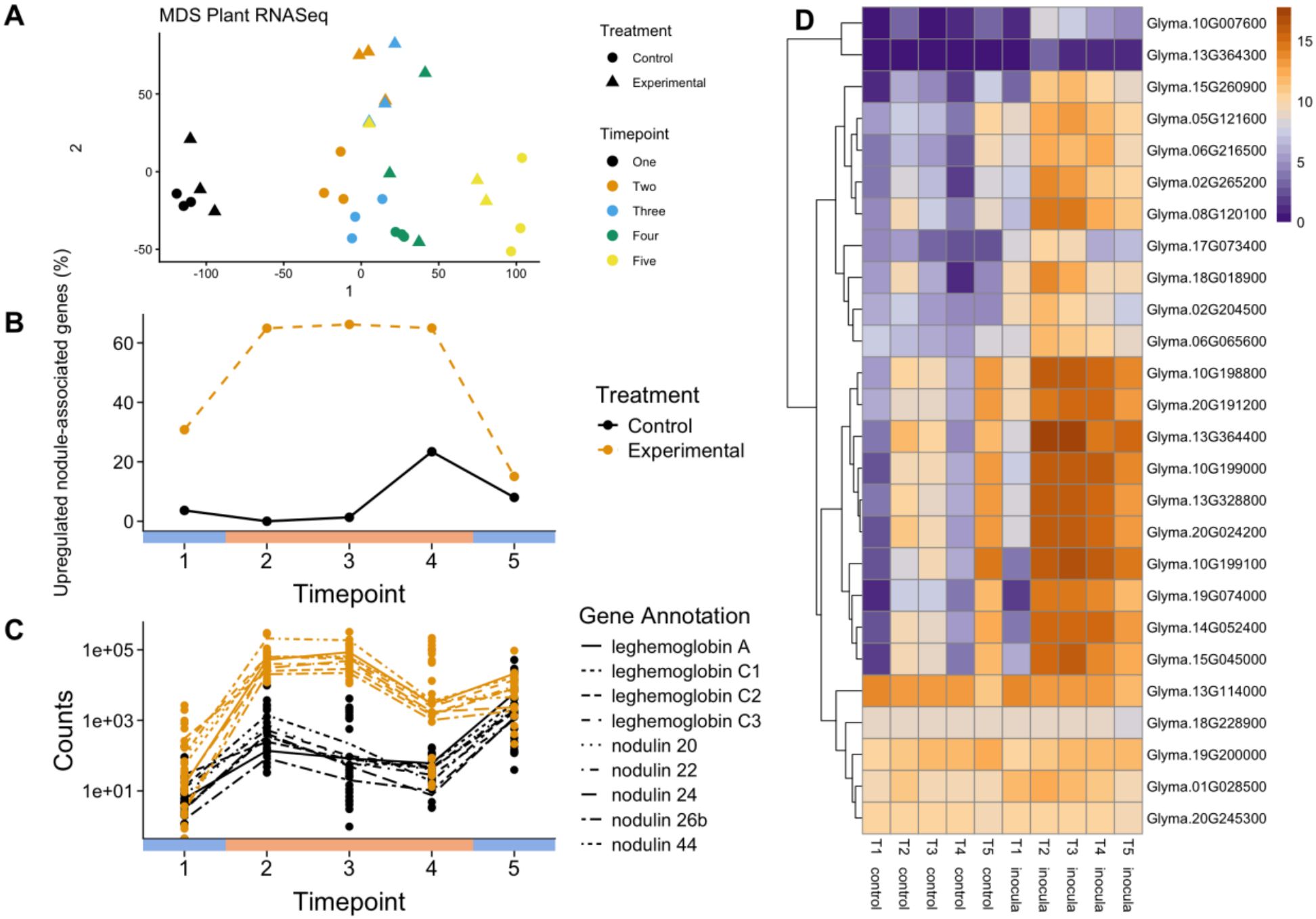
Inoculation impacts overall and nodule-specific plant gene expression. a, MDS ordination of plant transcriptomics with points colored by timepoint and shape indicating inoculation status. **b,** Percentage of differentially expressed genes which mapped to the nodule more than any other plant tissue using the Soybean RNASeq Atlas. Lines represent the percentage of genes associated with nodules at each stage for inoculated (orange) and control (black) samples. **c,** Normalized expression counts for a subset of nine genes highly related to nodule activity. Each point represents the expression from one inoculated (orange) or control (black) sample at a single timepoint. Lines represent the means of the three plants for each gene at each time point **d,** Heatmap of log2(x+1) transformed DeSeq2 normalized counts of 26 genes from the nodulation gene ontology (GO) term. Purple represents low expression while orange represents high expression. The bar below plots represents well-watered vs drought conditions for each sampling point with well-watered conditions represented by a blue bar and drought conditions represented by an orange bar.

Inoculated samples consistently had a greater percentage of differentially expressed genes associated with nodule tissue. This was particularly clear throughout the low moisture stress period (T2, T3, T4), during which more than 60% of the upregulated genes in inoculated samples were associated with nodules while upregulated genes from control samples were not associated with nodule tissue until timepoints four and five (Figure 3B). Nine genes (leghemoglobin and nodulin genes) that had been previously identified as being most highly associated with nodule tissue compared to other tissues in soybean were further analyzed^29^. These nine genes had higher expression in inoculated samples compared to controls throughout the experiment until expression among control samples equalized at the final sampling point (Figure 3C). Additionally, inoculation impacted a larger suite of genes from the nodulation GO term related to nodule formation and function, including genes encoding for early nodulin, nodulin, and leghemoglobin (Table S3). The expression of many of these genes was initiated earlier among inoculated samples (T2 and T3) followed by an increase in the expression among control samples at T4, while other genes were consistently expressed across control and inoculated genes regardless of timepoint (Figure 3D).

### Inoculation Impacts Metabolic Profile

We used untargeted metabolomics data collected from plant roots via LC/MS to assess metabolic responses to inoculation with hub taxa defined communities. Treatments were most distinct at the second sampling point (drought initiation) where control and inoculated samples clustered separately in ordinations created from both positive and negative mode data (Figure 4A, 4B). However, global metabolic profiles were primarily structured by timepoint, and the impact of treatment was insignificant (Table S4). Among all metabolites, compounds were dominated by fatty acids, amino acids, terpenoids, and carbohydrates regardless of sampling point (Supplementary Figure 3A, 3B). A small number of differentially abundant metabolites were identified by comparing treatments within each timepoint. In positive mode, 165 differentially abundant metabolites were identified between treatments across all timepoints while 56 were identified in negative mode (Table S5). There was no clear pattern of chemical class as identified by the NPC pathway among differentially abundant metabolites and many were not annotated to the pathway level (Supplementary Figure 3C,D). Amino acid-containing compounds were consistently more abundant in inoculated samples compared to control samples, especially as detected in negative ion mode, but differences were not significant (Figure 4C,E). Isoflavonoids, which are derived in part from polyketides and contain signaling molecules from legumes to rhizobia, spiked in inoculated plants at the T2 sampling point corresponding to increases in nodule gene expression (Figure 4D,F). Additionally, among isoflavonoids, specific compounds corresponding to nodulation signaling (daidzein and O-methoxy genistein) also peaked in abundance among inoculated samples at T2 (Supplementary Figure 4).

**Figure 4:**
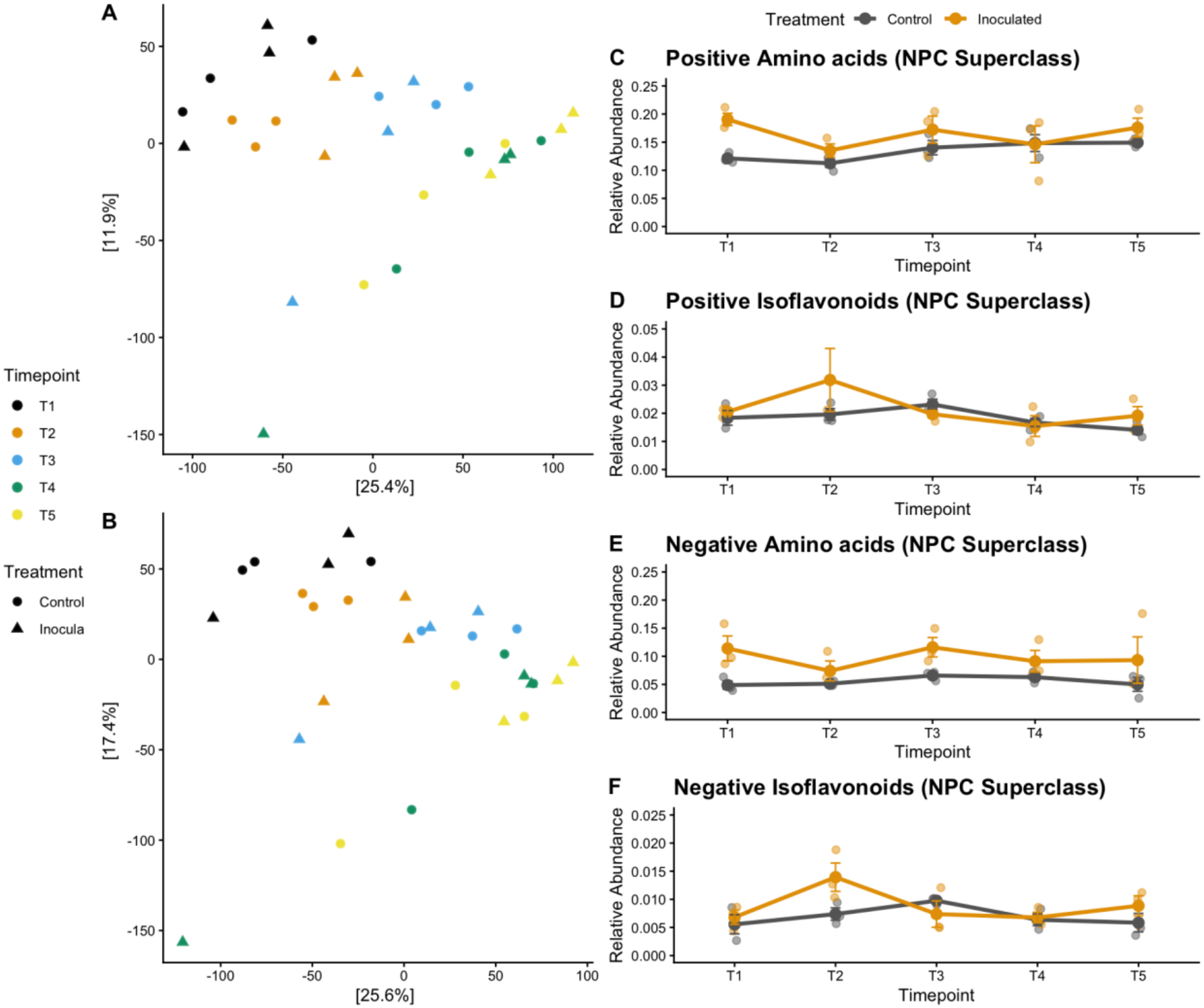
Inoculation impacts plant metabolic profiles. a-b, Non-metric multidimensional scaling (NMDS) ordination of positive mode **(a)** and negative mode **(b)** data showing timepoint (color) and inoculation status (shape). **c-f,** Line plots showing the relative abundance of amino acids and isoflavonoids in inoculated (orange) vs control (black) samples from positive mode (**c,d)** and negative ion mode (**e,f**). The line passes through the mean for a treatment at that timepoint and the whiskers represent +/-one standard error (SE) around the mean.

### Inoculation Impacts Root-Associated Microbial Community Activity

We sequenced both DNA and cDNA 16S and ITS amplicons and accounted for cDNA:DNA ratios to assess how defined community inoculation impacts plant microbiome community structure and activity. Based on DNA amplicons, microbial inoculation generally did not have a significant effect on root microbial communities, which were primarily structured by timepoint (Figure 5A, Supplementary Figure 5A, Table S6). Soil prokaryotic communities varied with timepoint but not inoculation and soil fungal communities were not structured by timepoint or inoculation (Supplementary Figure 5B,C, Table S6). Inoculated hub taxa did not show consistent increases in relative abundance compared to controls with substantial variation by timepoint (Supplementary Figure 6).

**Figure 5:**
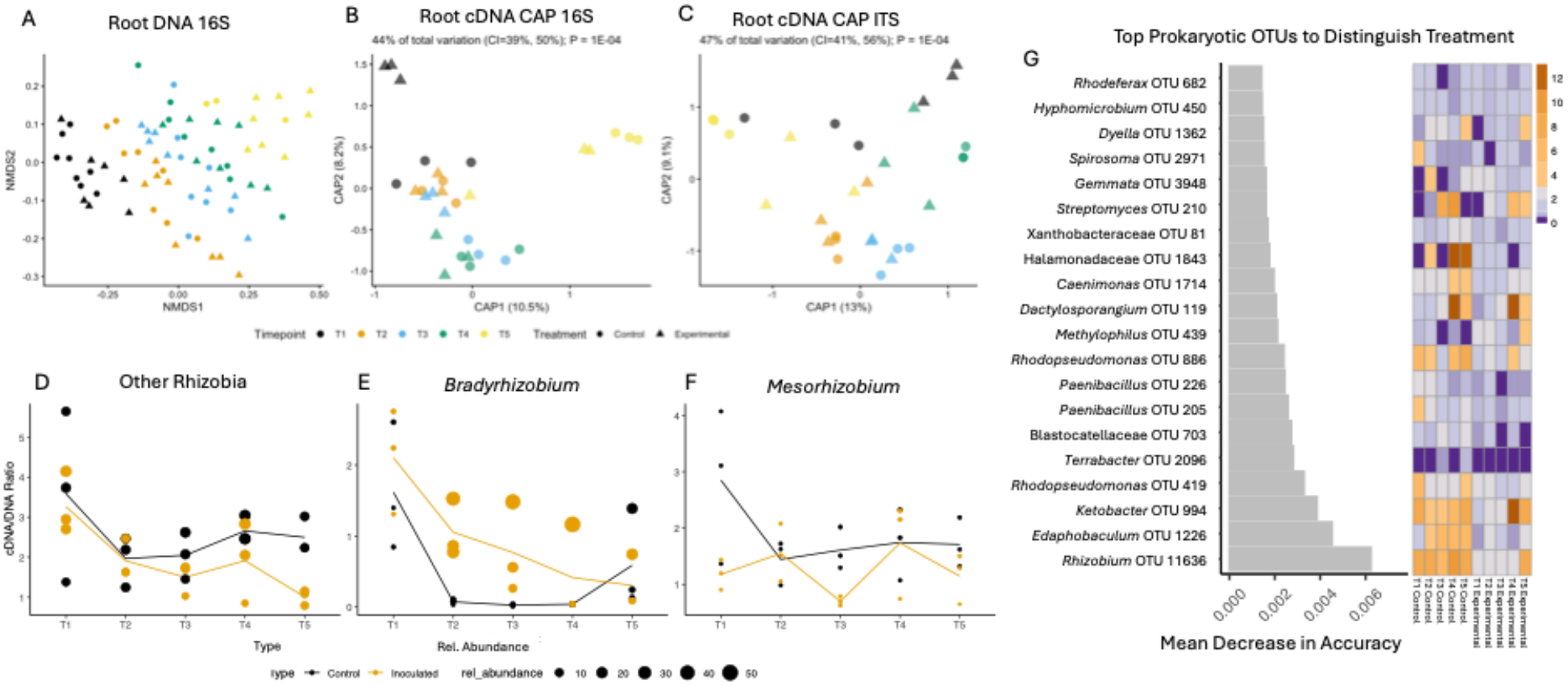
Hub taxa impact the activity of bacterial communities. **a,** Non-metric Multidimensional Scaling ordination of root prokaryotic communities assessed with DNA amplicons **b,c** Constrained ordinations showing the impacts of timepoint and treatment on microbiome activity as assessed by cDNA:DNA ratios of 16S and ITS amplicons **d-f,** activity of rhizobia as assessed with cDNA:DNA ratios. Experimental samples are colored orange, and control samples are black. The line passes through the mean for a treatment at that timepoint. Point sizes are proportional to the relative abundance. **g,** random forest identification based on cDNA:DNA ratios of the most important taxa (by mean decrease in model accuracy) for distinguishing treatments. Heatmap indicates the cDNA:DNA ratios of each identified OTU across treatments and timepoints.

However, assessments of ITS and 16S rRNA cDNA/DNA ratios, which reflect microbial activity, indicated differences due to microbial inoculation and sampling point. Additionally, PERMANOVA results indicated a significant interaction between the two factors (Table S6). Constrained ordinations of prokaryotic cDNA/DNA ratios, indicating only differences due to timepoint and inoculation accounted for 44 and 47% of total variation among prokaryotic and fungal communities respectively (Figure 5B, 5C). Among fungal and prokaryotic communities, separation between treatments varied by timepoint, accounting for the significant interaction between the factors, and cDNA:DNA ratios showed highly distinct microbial activity at T1 (Figure 5B,5C). Ratios of cDNA/DNA indicate differences in rhizobial activity between inoculated and control samples. Control samples showed higher cDNA/DNA ratios of other rhizobia (*Allorhizobium-Neorhizobium-Pararhizobium-Rhizobium*) while inoculated samples displayed higher ratios of the soybean symbiont, *Bradyrhizobium*, prior to the final sampling point, and correlated with differences in nodule gene expression (Figure 5D,5E). There were no consistent differences for *Mesorhizobium* (Figure 5F). Random forest analysis of prokaryotic cDNA/DNA ratios distinguished control and inoculated samples with an OOB error rate of 16.67% using a model based on 300 OTUs. The most important OTUs for distinguishing control and inoculated samples included a *Rhizobium, Edaphobaculum*, and a *Ketobacter* (Figure 5G). *Rhizobium* OTU 11636 had a higher activity ratio in control samples until the final sampling point (Figure 5G). *Bradyrhizobium* OTU 2 was among the 300 OTUs used for model creation but was not among the top 20 OTUs for distinguishing treatments shown in Figure 5. Random forest models based on fungal cDNA:DNA were unable to distinguish between control and experimental treatments.

Correlation networks were created to assess if hub taxa impact microbiome structure. The control network was slightly denser than the inoculated network (0.0195 vs 0.0191) and contained a higher number of nodes and edges following the filtering of OTUs. The control and inoculated networks each contained OTUs whose ITS or 16S sequences were >98% matches to sequences of each inoculated taxon. The only inoculant which was detected as a hub (top 10% of degree and betweenness centrality) was the OTU matching *Humicola* (OTU 212), and this OTU was only classified as a hub in the inoculated network. Despite the decreased density and lower number of edges in the inoculated network, several OTUs matching inoculant taxa were more highly connected in the inoculated network, even if not at the threshold used to denote a hub taxon. For instance, *Caulobacter* (27 vs 14), *Streptomyces* (21 vs 17), and *Humicola* (38 vs 22) had higher degrees in inoculated networks compared to control networks. In each network, *Streptomyces* primarily had negative connections to other taxa (inversely correlated) while other taxa were primarily enriched in positive interactions (Figure 6A). *Caulobacter and Massilia* mostly had positive interactions with other Proteobacteria while the interactions for other hub taxa were more phylogenetically varied (Figure 6B). *Caulobacter* OTU 65 had positive correlations with several rhizobial taxa, but none of the OTU matches to hub taxa were directly connected to *Bradyrhizobium*.

**Figure 6:**
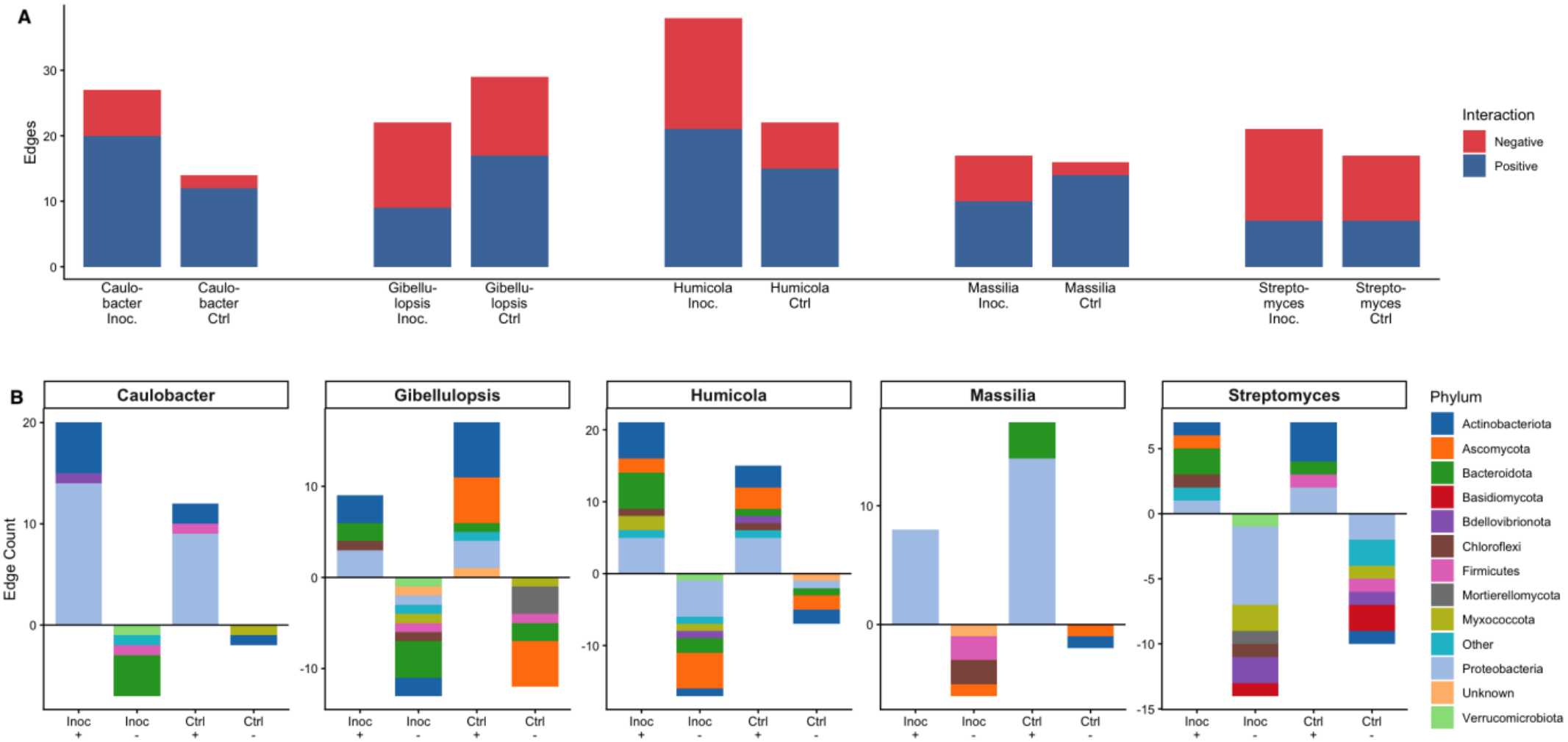
Network analysis shows altered connectivity for some hub taxa. **a,** Connectivity of the OTUs which best matched inoculated taxa. **b,** Taxonomic identity of taxa connected to inocula taxa.

### Impacts of Inoculation of Individual Microbes

Follow up experiments in growth chambers indicated that plant growth was most substantially enhanced with multi-member hub taxa defined communities under low-moisture and well-watered conditions. However, individual inoculations of *Streptomyces* and *Caulobacter* significantly increased plant biomass under low-moisture conditions and impacted plant biomass, but not significantly under well-watered conditions (Figure 7A). Plate assays were used to directly interrogate key functional intermicrobial interactions. These bioassays demonstrated that *B. diazoefficiens* growth is positively impacted by proximity to *Caulobacter* sp. RL271 and *Streptomyces* sp. RL170, but the interaction is medium dependent and only apparent on soil extract media, but not R2A (Figure 7B, C). In these bioassays, *Caulobacter* growth was enhanced when close to *B. diazoefficiens*, regardless of media type. *Streptomyces* growth was enhanced by proximity to *B. diazoefficiens* only on soil extract agar (Figure 7B). On soil extract agar, the morphology of *B. diazoefficiens* was also influenced by proximity to *Caulobacter* or *Streptomyces*. Cells growing near these microbes are uniform rods that form rosettes (clusters of polarly-attached cells), while more distant cells are non-uniform, branched and less adhesive. *Bradyrhizobium* morphology was not substantially altered by proximity to *Caulobacter* or *Streptomyces* on R2A (Figure 7D, E).

**Figure 7:**
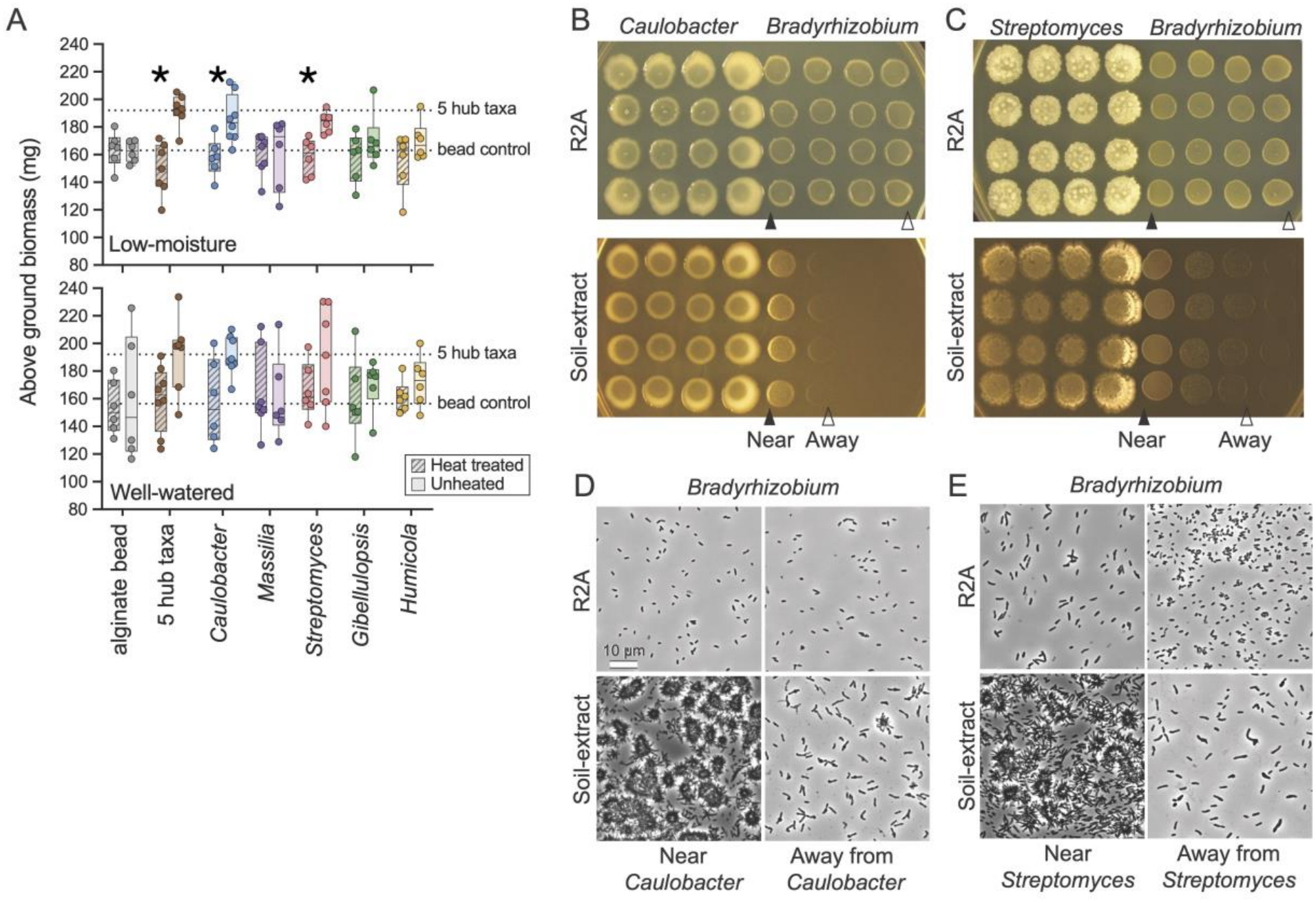
Individual microbes impact plant growth. **A** Boxplot showing the impacts of individual microbes on plant biomass in well-watered and low moisture conditions. The upper dotted line corresponds to the mean biomass of plants inoculated with the five-member hub community. The lower dotted line corresponds to the mean biomass of plants inoculated with non-heated, alginate only control beads. Whiskers are plotted as max to min and the midline is the median while the box is 25-75 percentile. * indicates significance (wilcox adjusted p value < 0.05). **b, c** Equivalent amounts of Caulobacter (left) or Bradyrhizobium (right) are arrayed in spots adjacent to each other and cultured on R2A (top) or soil extract agar (bottom) and imaged after 1 week of growth **d,e** Phase-contrast images of *Bradyrhizobium* cells scraped from the plates in B from regions near *Caulobacter* or *Streptomyces* (illustrated by filled arrows) or away from *Caulobacter* and *Streptomyces* (illustrated by open arrows) on the left and right respectively. Scale bar is 10 μm.

## Discussion

Hub taxa are defined by their high interconnection to other microbes in soil and plant microbiomes, and in these systems are thought to be key modulators of plant-microbiome functioning. Our results support the hypothesis that enriching hub microbial taxa would positively impact the response of soybean seedlings to low moisture stress. This response is likely mediated, at least in part, by interactions with other microbes as hub inoculations were found to alter activities associated with a key non-hub microbe, *Bradyrhizobium*. This is a crucial finding, as severe drought stress in soybean can be compounded by the senescence of nodules and the cessation of nitrogen fixation^26,27^.

Nodule-related gene expression and metabolites potentially associated with nodulation showed increases in abundance at the onset of water limitation (T2) among inoculated plants, while signatures among control plants were reduced until later, when watering was resumed (T5) (Figure 3,4). This may indicate continued nitrogen fixation, allowing for continued plant growth through drought stress^30^. Our metabolomics data indicate that inoculated soybeans experienced earlier plant-*Bradyrhizobium* signaling as reflected by a spike in isoflavonoids including genistein and daidzein which are essential for the establishment of symbiosis between soybean and *Bradyrhizobium*^31^. The earlier production of flavonoids can be crucial to earlier nodulation, and flavonoid production can be stimulated by other microbes^32^. Increased flavonoid production may provide a method by which microbial inoculation stimulates nodule activity and plant growth. This result was supported by transcriptomics data that revealed increased expression of early nodulin, nodulin, and leghemoglobin genes which function in nodule formation and activity. This continued production of leghemoglobin-related transcripts indicates that nodules were not senescing in inoculated samples^27,33^. Although nitrogen fixation was not directly assessed in this work, molecular signals give a strong indication of early initiation and continuation of nitrogen fixation among inoculated plants which would be expected to lead to increased aboveground biomass.

Inoculants also impacted the microbial portion of the soybean holobiont through differential recruitment of rhizobia and altered microbial activity. Although microbial communities as assessed with DNA amplicon sequencing were not altered, hub inoculation appeared to change microbial activity, as indicated by cDNA:DNA ratios of both 16S and ITS markers. This difference in microbial activity may relate to factors determined by priority effects such as nutrient availability and niche modification which may primarily impact microbial activity through metabolic shifts among taxa while factors such as niche exclusion may impact the presence of taxa^34^. Alternatively, the presence of relic DNA from dead microbes may obscure differences between inoculated and control samples in the DNA-based analysis^35^. In addition to overall shifts in microbial activity, inoculated plants showed increased *Bradyrhizobium* activity, while the activity of a *Rhizobium* OTU was the most important taxon for distinguishing control and inoculated plants and showed increased activity in control plants (Figure 5). These differences may be significant as the colonization of legumes by less efficient rhizobia has been shown to result in reduced N fixation, leading to a reduction in aboveground biomass and nitrogen content as well as restructuring of root microbiomes^36,37^. Differences in the early colonization of rhizobial strains can have lasting impacts due to priority effects whereby early arriving taxa occupy an ecological niche and prevent its further colonization by other taxa^17^. This may be the case among rhizobia as *Rhizobium* generally grows faster than *Bradyrhizobium* which may allow *Rhizobium* to colonize roots and occupy the niche prior to the arrival of *Bradyrhizobium*^38^. In *Medicago lupulina*, it has been shown that when a less effective nitrogen fixer arrives prior to a more efficient strain, colonization by the more efficient strain is reduced leading to lower N fixation and reduced plant performance^39^. This may be the case in the present study as *Bradyrhizobium* taxa are generally considered to be superior symbionts for soybeans, but slower growth may have hampered colonization among control plants.

The inoculated taxa that increased plant biomass generally did not show a clear increase in relative abundance compared to controls, but abundances were not measured using a quantitative method such as qPCR. Experiments were performed in natural soil of the same environment from which the taxa were isolated, and therefore the presence of taxa matching hub inoculants in controls was expected. Additionally, short read amplicon sequencing lacks the resolution to distinguish between species and strains within a genus^40^. Foundational work has also demonstrated that inoculated strains can impact the microbiome without persisting and that transient taxa can substantially impact the microbiome^41,42^.This may support the priority effects framework where inoculants in this study altered microbiome assembly prior to the sampling period, resulting in lasting microbiome differences. This agrees with previous observations across environments that high abundance is not necessary for microbial taxa to act as hubs or keystone species and that rare taxa are often highly important in the structuring of microbiomes^43,44^. None of the inoculant taxa were directly connected to *Bradyrhizobium* OTU 2, but this may be due to the high abundance of *Bradyrhizobium* across all samples, making it difficult to track correlated changes in abundance. The increased connectivity of *Caulobacter*, *Streptomyces,* and *Humicola* in the experimental treatment indicates that inoculation caused microbiome restructuring. In contrast, inoculation did not change the connectivity of *Gibellulopsis* or *Massilia*, possibly indicating that inoculation did not impact their colonization success or interactions with other microbes. Microbial hubs may utilize different mechanisms for manipulating the microbiome. For example, *Streptomyces* primarily displayed negative interactions, possibly reflecting a niche exclusion or niche inhibitory modification strategy through the well-characterized production of secondary metabolites by *Streptomyces*^46^. Antibiotics may play outsized roles during drought stress, as previous work has postulated that antibiotics have closer interactions with cells in dry soils^47^. In contrast, *Humicola* and *Caulobacter* increased both positive and negative correlations indicating that these hubs may have employed other methods such as niche facilitation, but the exact impacts of hub taxa remain unclear.

In addition to restructuring the microbiome, *Caulobacter* and *Streptomyces* were the only hub inoculants that clearly increased plant biomass in single taxon inoculations into living soils (Figure 7). However, *Humicola* restructured the microbiome as shown by increased connectivity, but did not significantly increase plant biomass. This may indicate that commensal hub microbes restructure the microbiome without substantial host benefit. *Streptomyces* are known to benefit host plants through the production of plant hormones including indole-3-acetic acid (IAA). The enrichment of *Streptomyces* in the plant microbiome has been shown to increase plant drought tolerance, possibly though the production of pteridic acids ^48,49,24^. This is supported by our results, as the impacts of *Streptomyces* were not significant under well-watered conditions. *Caulobacter* have historically been considered to be members of oligotrophic, aquatic microbiomes, but increasingly *Caulobacter* have been detected as members of plant and soil-associated microbiomes. *Caulobacter* has even been detected as a microbial hub in the phyllosphere microbiome of *Arabidopsis*^45,50,51^. Although *Caulobacter* have been shown to promote plant growth, the specific mechanisms underlying this trait have not been identified^52^.

On-plate assays provide evidence for growth enhancing impacts of *Caulobacter* and *Streptomyces* inoculants on *Bradyrhizobium*. Reciprocally, *Caulobacter* and *Streptomyces* showed enhanced growth near *Bradyrhizobium*. These interactions may be common as *Bradyrhizobium* are often slow growing and co-inoculation with other bacteria is known to improve colonization and plant growth, possibly due to increased fitness of *Bradyrhizobium* in the presence of other taxa^27,53,54^. The polar clustering of *Bradyrhizobium* cells in rosettes in proximity to *Caulobacter* and *Streptomyces* may reflect increased elaboration of a unipolar polysaccharide (UPP) adhesin which is critical for attachment to surfaces including roots^55–59^. Together, these results demonstrate that inoculation of soybean plants with microbial hubs leads to more robust growth of soybean seedlings throughout a period of drought, due at least in part to the promotion of *Bradyrhizobium* activity and colonization through microbe-microbe interactions. This in turn appeared to lead to increased nitrogen fixation that is expected to be crucial under drought and the low nutrient conditions of the sandy, unfertilized soil present in this study.

Together, these bioassay, metabolite, microbiome, and transcriptomic results provide a basis for understanding how hub microbes impact the functioning of plant holobionts under adverse conditions. These results demonstrate that hub microbial inoculants can benefit plants not only through direct interactions with their hosts but also indirectly by restructuring the microbiome and modulating the activity of key plant symbionts. This work provides a foundation for uncovering the mechanisms by which hub taxa restructure microbial communities and identifying the conserved microbial traits that underpin their ability to influence microbiome composition and function.

## Materials and Methods

Hub taxa were identified from 16S and ITS rDNA amplicon sequencing data of the roots of no-till soybeans grown at the Kellogg Biological Station Long Term Ecological Research site (KBS LTER) in 2018^60^. No-till fields were selected as conservation tillage is known to enhance drought resilience^28^. Amplicon sequencing and sampling methods are available in Longley et al. 2020. In addition to amplicon sequencing, a culture collection of 415 bacterial and 820 fungal isolates was created from soybean plant tissues at various growth stages (See Supplementary Methods). Networks were created using root 16S and ITS amplicon datasets filtered to include OTUs that were detected in half or more of the no-till root samples from the three soybean growth stages sampled in 2018 (V2, R3, R6). Methods for hub identification were adapted from Agler et al. 2016^45^. Hub OTUs were identified by being in the top 10% of the measures of degree and betweenness centrality among all nodes in the co-occurrence network. Sequences of hub taxa were then compared to those resulting from bacterial and fungal culture collections isolated from soybeans in 2018. Isolates were chosen if they had a 100% ITS or 16S rDNA sequence similarity to hub OTUs, and if they had been isolated from no-till soybean roots. Additionally, taxa from genera enriched in pathogens (*Fusarium* etc.) or those whose identities were ambiguous were not included. Using these criteria, the five hub taxa used in this study were selected for defined community and individual growth experiments. A summary of the five taxa identified as hubs and used as inoculum is shown in Table S1.

### Inoculum Preparation

Microbes used in this study were grown on expanded clay beads (Hydroton, USA) weighing between 0.35g and 0.5g, that were first sterilized with a forced air-dry heat oven (Xingchen Instruments, China) by heating glass jars containing clay beads for 4 hours at 200°C. 75 sterilized clay beads were then placed into 250 mL flasks containing 150 mL of Luria-Bertani (LB) broth for *Streptomyces,* Peptone Yeast Extract (PYE) broth for *Caulobacter*, Reasoner’s 2A (R2A) broth for *Massilia*, or Malt Extract Broth (MEB) for fungal isolates. Bacterial strains were grown in flasks with expanded clay beads on a rotating shaker at 100 rpm until they reached a concentration level between 10^7^and 10^9^ colony forming units/ml (CFUs). Fungal strains were grown in stationary flasks with expanded clay beads for 10 days. Following the growth of the strains and colonization of expanded clay beads, beads were dipped into a 1% alginate solution, immediately followed by dipping beads in a 2.5% CaCl2 solution to seal the beads. Once the beads were sealed, they were washed in sterile DI H2O to remove any excess CaCl2, allowed to dry in a laminar flow hood overnight, and then refrigerated at 4°C until use. Control treatments were made by growing microbes on expanded clay beads, sealing with alginate as described above, and then heating the beads to 200°C for 4 hours in a dry heat oven (Xingchen Instruments, China). Such controls account for the addition of nutrients from cells and alginate similar to the inoculum, but without the addition of live microbial inoculum.

### Greenhouse Low-Moisture Experiment Setup

Soil for use in greenhouse experiments was collected from the no-till managed lysimeter fetch field at the Michigan State’s Kellogg Biological Station (Hickory Corners, MI) to replicate the no-till conditions from which the microbes were isolated. Prior to use in experiments, soil was stored at 4°C. In February of 2021, field soil was mixed with playbox sand (Quikrete, USA) to a proportion of 25% soil, 75% sand in order to maintain soil drainage when placed in pots. Prior to adding the soil mixture to 500 mL pots, the bottom of each pot was lined with approximately half an inch of pea gravel to prevent leaking of the soil mixture. Pots were then weighed to ensure that equal amounts of gravel had been added to each pot. Next, the soil/sand mixture was added to each pot to a level of 5.7 cm below the lip of the pot. Inoculated or control expanded clay beads (one bead of each microbe) were then placed on top of this layer of soil mixture and covered with another 1 cm layer of the soil mixture. One Williams 82 soybean seed/pot was placed directly on top of this layer covered with the soil mixture to a planting depth of 3.8 cm.

Pots were weighed again and substrate was added or removed to ensure that all pots had equal mass. Water was then added to field capacity by watering pots until water began draining from the pot and was allowed to drain until dripping stopped. Ten pots were weighed after water had stopped draining. The average mass of these 10 pots was used as the field capacity standard for the remainder of the experiment. Dry pots containing beads, soil, and seeds weighed 600g and the addition of water resulted in a field capacity of 690g. Pots were randomly placed in flats, and each flat contained nine control pots and nine inoculated pots. All pots were then watered to the mass of the field capacity standard. Following planting, pots were watered every other day; water was added until each pot reached the field capacity standard. This method accounted for unequal drying rates in the greenhouse. For example, if a pot had dried relatively more than the others, it would receive more water to reach field capacity. Pots were moved to different positions in each flat at each watering, and the position of flats were changed to ensure randomization in drying rates throughout the experiment. Plants were grown in a greenhouse at Michigan State University, with a 12-hour photoperiod and temperature set to 23.8°C during the day and 20.5°C at night. After seedlings reached the VC growth stage (unifoliate leaves fully emerged, 16 days post-planting), the low moisture stress experiment began by reducing watering to 50% of field capacity for 18 days. Throughout the low-moisture stress experiment pots were watered to equal weights of 645g. On the 34th day, field capacity watering was resumed, and final sampling was performed at day 40 (Table S7). Plants reached approximately the V3 growth stage by the end of the experiment, representing three sets of trifoliate leaves unfurled^61^.

### Sample Collection and Phenotyping

Starting two days before the low-moisture stress experiment, sample collection for plant phenotyping began. Every other day prior to watering, 13 control and 13 inoculated plants were assessed for photosynthesis measurements using the PhotosynQ system^62^. Starting at day 0 of the low-moisture stress period (16 days post planting) and then every 6 days after, five control and five experimental sample root systems were destructively sampled for RNA and metabolites by removing the plant from the soil, briefly washing with sterile DI water, and quickly blot drying with a sterilized paper towel prior to flash freezing the entire root system with liquid nitrogen. At each timepoint, three samples from each treatment were used in RNA and metabolite extraction, but five samples were collected in case of failure to generate usable RNA from a sample. After removal from the soil, samples were processed for a maximum of 15 seconds prior to freezing. Samples were then transported from the greenhouse to the lab where they were stored at -80°C until further processing.

At each time point, eight additional plants were destructively sampled for root and aboveground phenotyping as well as DNA extraction from roots and rhizosphere soil. Rhizosphere soil was sampled by shaking soil from the root system into paper envelopes. Aboveground tissue for biomass measurements was sampled by cutting the aboveground plant from the root system and placing it in paper envelopes. Roots were sampled by placing the entire root system in Whirl pak bags (Whirlpak, United States). Roots were then transported to the lab where they were carefully washed with 0.1% Tween 20 and sterile DI water while avoiding the removal of nodules which were counted following washing. Prior to destructive nucleotide and metabolite extraction, plants selected for RNA/metabolites and DNA extraction were analyzed for photosynthesis measurements as described above. PhotosynQ measurements were carried out every two days until the end of the experiment, while destructive samplings for molecular measurements were carried out every six days. The distribution of samples taken and an explanation of the five timepoints is shown in Table S7. Following imaging of aboveground plant tissue, plants were dried for five days at 60°C prior to assessments of aboveground dry biomass. Plants were weighed on consecutive days to ensure that plant weights were no longer decreasing, indicating complete drying.

### Individual Microbe Follow-up Experiments

To assess the impact of individual microbes on soybean seedlings compared to the use of the five inoculants together, experiments were performed with each individual hub taxon. Using the same soil mixes as discussed above, soybeans were inoculated using expanded clay beads as described above. Individual microbe treatments were established by placing five beads of the single microbe below the seed at planting and controls were established as described above. To assess the impact of dry heating alginate, microbe-free beads coated with alginate were compared to microbe-free, alginate coated expanded clay beads which had been heated to 200°C for 2 hours. This control ensured that phenotypic differences were not due to differences in dry heated alginate vs non-heated alginate. Seven plants of each individual microbe and respective controls were established in addition to the combined inoculum described above. The experiment was performed twice: first by maintaining well-watered conditions throughout, and then with the same low-moisture stress conditions as described above. These experiments were carried out in a Percival GR-36VL growth chamber (Percival Scientific, USA) for a period of 10 (well-watered) or 12 (low-moisture conditions) days after plants reached the VC growth stage. Light in the growth chamber ranged from 103 µmol to 118 µmol (measured at 3 points on each of the four chamber shelves). Plants were grown with a 12-hour photoperiod at 23.8°C during the day and 20.5°C at night. Following the growth period plants were destructively sampled and assessed for dry biomass after drying in a dry oven at 60°C for five days. In growth chamber low-moisture stress experiments, plants were watered to equal weight every four days instead of every other day due to the greater moisture retention of the growth chamber environment. Additionally, to reduce the buildup of humidity in the chamber two Petri dishes filled with silica beads were placed on each shelf and were refreshed every other day.

### Imaging and Analysis

Following sampling, aboveground plant tissues and washed roots were imaged using an Epson Perfection V700 Photo scanner (Epson, Japan). Root and aboveground tissue scans were pre-processed by removing the background with the canva imaging tool (https://www.canva.com/). The images were then converted to black on a white background using Imagej^63^. Aboveground plant tissues (including stems and leaves) were assessed for area using ImageJ with a scale created from a ruler visible in the images^63^. Root images were analyzed with Rhizovision explorer to quantify the number of root tips, total root length, root diameter, and root volume^64^.

### Extraction of Nucleic Acids

Following sampling and imaging, roots and soils (for DNA) were dried with silica beads for two weeks. DNA was extracted from approximately 50 mg of dried root tissue using the Mag-Bind Plant DNA Plus Kit (Omega Bio-Tek, United States). DNA was extracted from approximately 50 mg of soil with the PowerMag Soil DNA Isolation Kit (Qiagen, United States) and the Kingfisher Flex System (Thermo Fisher Scientific, United States). Root samples for RNA extraction were ground with dry heat sterilized (240c for 4 hours) and RNASE Zap (Sigma-Aldrich, USA) treated mortars and pestles. Liquid nitrogen was added to mortars and pestles before and during grinding to ensure that roots remained frozen. Following grinding, RNA was extracted from approximately 50 mg of ground root tissue per sample using the RNeasy plant mini kit (Qiagen, United States). RNA was eluted in 50 µl of water. In addition to RNA and DNA, aliquots of cDNA for amplicon sequencing of 16S and ITS cDNA were created from RNA samples using Goscript Reverse Transcriptase with 1 µL of extracted RNA (Promega, United States).

### Metabolite Extraction

Prior to extraction, frozen root tissue was ground to a fine powder on liquid nitrogen in heat-sterilized mortar and pestles. Non-target metabolites were extracted with acetonitrile: isopropanol: water in a proportion of 3:3:2. The extraction solvent contained telmisartan at a concentration 0.5 µM as an internal standard. 1.5 mL of extraction solvent was added to a maximum of 0.15g of ground root tissue and samples were left overnight at -20°C. The following day, 200 µL of this solution from each sample was transferred to glass autosampler vials which were stored at -80°C until processing at the MSU metabolomics core.

### LC-MS of Non-Target Metabolomics

Samples were analyzed on a Waters G2-XS Q-Tof mass spectrometer interfaced with a Waters Acquity UPLC. Five µl per sample was injected onto a Waters Acquity UPLC HSS-T3 column (2.1x100 mm) at 40°C. Compounds were separated using a binary gradient as follows: initial conditions were 100% mobile phase A (10 mM ammonium formate in water) and 0% mobile phase B (acetonitrile), hold at 100% A for 1 min, linear ramp to 99% B at 16 min, hold at 99% B until 18 min, return to 100% A at 18.01 min and hold until 20 min. The flow rate was 0.3 ml/min. Mass spectra were obtained by electrospray ionization operating in either positive or negative ion mode with a capillary voltage of 3.0 kV (positive) or 2.0 kV (negative), source temperature of 100°C, cone voltage at 35 V, desolvation temperature of 350°C, desolvation gas flow of 600 L/hr and cone gas flow of 50 L/hr. Data were acquired using a data-independent MS^e^ method (0.2 second scans with fast switching between no collision energy and using a collision energy ramp of 20-80 V) across an m/z range of 50-1500 while using the dynamic range enhancement setting. Lockmass correction was performed in Masslynx software using leucine enkephalin as the reference compound.

### Amplicon Library Preparation

Amplicon libraries were created from extracted DNA and cDNA using a three-step PCR protocol as described previously^60,65^. Briefly, prokaryotes were amplified with the 515F - 806R primer set and fungi were amplified with the ITS1F - ITS4 primer set^66,67^. The first step in the library construction utilized unmodified primers to enrich in targeted taxa, the second step used primers with frameshifts, and the third step incorporated unique 10 nucleotide barcodes^68^. Details on primers and amplification are available in Table S8 and S9. Following amplification, samples were run on the Qiaxcel Advanced automated electrophoresis system (Qiagen, United States) to ensure amplification. Next, libraries were normalized to equal concentration with the SequalPrep Plate Normalization Kit (Thermo Fisher Scientific, United States). Following normalization, libraries were combined and concentrated with Amicon Ultra 0.5 mL 50k filters (EMD Millipore, Germany). After libraries were concentrated, they were cleaned with Ampure XP magnetic beads to remove small fragments and primer dimers (Beckman Coulter, United States). Cleaned libraries were again assessed with the Qiaxcel Advanced system to ensure that all small fragments were removed. Amplicon libraries were then submitted to the MSU Genomics Core and sequenced with Illumina MiSeq V3 600 cycles kit (Illumina, United States). Raw amplicon sequencing data is available on NCBI SRA under PRJNA825108.

### RNA Quality Analysis and Sequencing

Following RNA extraction, extracts were quantified using the Qubit RNA HS Assay Kit (Thermo Fisher Scientific, United States) and analyzed using the Agilent 2100 Bioanalyzer (Agilent, United States). Samples with concentrations above 50 ng/ul and RIN quality values above 7.5 were submitted for sequencing. Samples that did not reach these thresholds were re-extracted from extra samples taken during sampling. 30 RNA samples were submitted to the MSU genomics core for Illumina Stranded mRNA library prep and sequencing across three HiSeq 4000 lanes using 50 bp single end sequencing. All samples were sequenced across the three lanes to avoid lane biases. Raw RNA sequencing data is available on NCBI SRA under the following accession number: PRJNA825532.

### Amplicon Data Processing

Raw data was downloaded and assessed for quality with FastQC V 0.11.5. Due to the lower quality of reverse sequences, only forward reads were analyzed for both loci. Following quality assessment, raw data was demultiplexed by 10 nucleotide barcodes using QIIME V1.9.1^69^. Next, primers and adapters were removed using Cutadapt V2.6^70^. Additionally, conserved regions (5.8S, LSU, SSU) of ITS amplicons were removed to improve taxonomic assignments by inspecting the location of conserved regions in an alignment of 500 sequences with SeaView^71^. Conserved sequences identified from this alignment were then used as markers to trim ITS amplicons. Next, length and quality statistics were assessed with USEARCH V10 and reads with an expected error rate above 0.5% were removed^72^. Prokaryotic reads were trimmed to equal length and sequences less than 260 bp in length were discarded. After removing low-quality reads, OTUs were created with a 97% clustering threshold using the UPARSE algorithm of USEARCH^73^. Taxonomy was then assigned to OTUs using CONSTAX V2^74,75^

### Amplicon Sequencing Statistical Analysis and Visualizations

Mapping files, OTU tables, representative sequences, and taxonomy tables were transferred to the R statistical environment and combined to create a phyloseq object with the *phyloseq* 1.36.0 package^76^. Prior to further analyses, OTU tables were assessed for contamination using the *decontam* 1.12.0 package^77^. Following removal of contaminants, ratios of numbers of cDNA reads to numbers of DNA reads were assessed for each OTU. Ratios were created by dividing the number of cDNA reads for an OTU by the average number of DNA reads for an OTU within a single timepoint and treatment (inoculated and control).

Prior to beta diversity analyses, OTU tables were normalized by cumulative sum scaling with the *metagenomeseq* 1.34.0 package^78^. Beta diversity was analyzed with the “ordinate” and “plot ordination” functions in the *vegan* 2.5.7 package^79^. Ordinations were visualized using principal coordinate analysis (PCoAs), and visualized patterns were assessed for statistical significance through PERMANOVA with the “adonis” function of *vegan*. Additionally, homogeneity of dispersion between groups was tested with the “betadisper” function in *vegan*. In the case of a significant PERMANOVA, variation confined only to differences in timepoint and treatment were visualized using canonical analysis of principal coordinates (CAP) with the ‘capscale’ function in. *vegan*^80^. Bipartite co-occurrence networks containing both prokaryotes and fungi were created from DNA amplicons and analyzed using the *SpiecEasi* package in R (Csardi and Nepusz, 2006; Kurtz et al., 2015). Networks were constructed with OTUs that were present in >50% of samples^81^.

### RNA Data Processing

Initial sequence quality was assessed with FastQC V 0.11.5. Following quality assessment, data from the three separate lanes were then merged for each sample. After merging, reads were trimmed to remove adapter sequences and low-quality reads with trimmomatic V 0.39; only reads of 30 bp or longer were retained for further analysis^82^. Next, SortMeRNA V 2.1 was used to remove any residual rRNA reads^82,83^. Transcripts were then quantified with Salmon, and a transcript index was created from the Williams 82 soybean genome published by the Joint Genome Institute (JGI)^84,85^. Quantified transcripts files were then transferred into the R statistical environment for analysis with *DeSeq2* V 1.32.0^86^.

Multidimensional scaling plots were created with variance stabilizing transformed (VST) data to assess clustering of samples based on plant transcript data. Genes were considered to be differentially expressed if they had an adjusted P value of less than 0.05 and an absolute value of log 2-fold change of greater than 0.585 (a 1.5X change in expression)^87^. Differentially expressed genes for each timepoint (control and inoculated) were annotated based upon the SoyBase genome annotation tool with the JGI Williams 82 genome^88^. Distributions of differentially expressed genes by timepoint were assessed for control and inoculated samples with *ggVennDiagram* V 1.2.0^89^. Differentially expressed genes were assessed for their relation to nodulation with the RNAseq atlas tool on SoyBase.org^29,88,90^. *DeSeq2* normalized counts for each gene in each sample were deposited to the NCBI Gene Expression Omnibus (GEO) under accession number GSE200609.

To further characterize nodule-associated gene expression, nine genes which were identified by Severin et al., 2010 as being highly associated with nodulation were assessed further. To assess expression patterns across a wider array of genes, differentially expressed genes were identified as being nodule-associated if the SoyBase.org RNAseq atlas indicated the highest expression for a gene in the nodule compared to other tissues^29^. This gene set was used to determine the proportion of differentially expressed genes (control and inoculated) related to nodulation at each timepoint. Additionally, log2(x+1) transformed normalized counts of genes matching the nodulation GO term from gprofiler were used to create a heatmap in *pheatmap* V 1.0.12 that assessed expression patterns of nodulation-related genes^91,92^.

### Non-Target Metabolomics Data Processing

Prior to further analysis, metabolites with relative mass defects (RMD) above 1200 were removed as these compounds likely represent non-organic contaminants^93,94^. Peak areas were normalized to the telmisartan internal standard and sample biomass using the following formula: metabolite peak area/telmisartan peak area/sample mass (mg) * 1e8. The MetaboAnalyst online tool V 5.0 was used to identify metabolites that were significantly differentially abundant between inoculated and control samples at each timepoint^95^. Metabolites were considered to be significantly differentially abundant if there was a T-test P value of less than 0.05 and an absolute value of log 2-fold change of greater than 0.585 (a 1.5X change in expression) to match threshold used in RNASeq results. Principal components analysis (PCA) plots and PERMANOVA were used to assess clustering of samples by timepoint and inoculation treatment. Putative annotations and molecular classes were assigned to compounds from positive and negative mode using the Sirius suite of tools and the ClassyFire and NPC classifiers^96–98^.

### In vitro bacterial co-culture

Liquid cultures of *Caulobacter* sp. RL271, *Streptomyces* RL170, and *Bradyrhizobium diazoefficiens* USDA110 were grown from colonies inoculated into R2A broth (premix from Teknova) and shaken at 30°C until turbid (1-2 days)^99^. Cultures were then spotted (5 µl per spot of cultures adjusted to 0.1 OD660) at increasing distances from each other on soil extract agar (20% soil extract, 1 g/L yeast extract, 5 g/L arabinose, 15 g/L agar) and plates were incubated at 30°C and imaged after 1 week. Soil extract was prepared according to DSMX recipe 98 (Rhizobium medium), except that soil was not dried prior to use. Briefly, approximately 400 g damp soil and 1 g Na2CO3 were mixed with 1 L water and autoclaved for 60 minutes at 121° C and >15 PSI. After the soil particulates settled overnight, the broth was decanted from the sediment and then centrifuged for 15 minutes at 10,000 rcf to remove fine particulates. The extract was then decanted from the pelleted particulates and stored in 50 ml aliquots at -20° C until use. After imaging the plates, patches of cells scraped from the plate were resuspended in water and imaged as wet mounts at 630 X magnification using a Leica DMI 6000 microscope with an HC PL APO 63× / 1.4 numeric aperture oil Ph3 CS2 objective. Images were captured with an Orca-ER digital camera (Hamamatsu) controlled by Leica Application Suite X (Leica).

## Data, code, and materials availability

Raw 16S and ITS amplicon sequencing data is available on the NCBI Sequence Read Archive (SRA) under bioproject PRJNA825108. Raw RNA sequencing data is available under bioproject PRJNA825532 and processed RNA sequencing data (differentially expressed genes, etc.) is available on NCBI’s Gene Expression Omnibus (GEO) under accession number GSE200609.

## Supplementary Materials

- Supplementary Figure 1-6
- Supplementary materials and methods
- Extended data: Table S1-S9

## Extended Data

**Table S1:** Hub inoculant taxa utilized in this study.

**Table S2:** Differentially expressed genes at each sampling timepoint.

**Table S3:** Nodulation GO term genes shown in Figure 3D.

**Table S4:** Permutational Multivariate Analysis of Variance (PERMANOVA) and betadisper (group dispersion) results characterizing the impact of timepoint and treatment on metabolic profiles. Significant (adjusted P < 0.05) results are shown in bold.

**Table S5:** Differentially abundant metabolites detected using MetaboAnalyst.

**Table S6:** Permutational Multivariate Analysis of Variance (PERMANOVA) and betadisper (group dispersion) results characterizing the impact of timepoint and treatment on microbial communities. Significant (adjusted P < 0.05) results are shown in bold.

**Table S7:** Sample collection plan and timeline.

**Table S8:** PCR cycling conditions used for building amplicon libraries.

**Table S9:** PCR recipes used in amplification.

