## Supplementary Data for "Microbial Hub Taxa Increase Soybean Plant Growth and *Bradyrhizobium* Activity Under Low-Moisture Conditions"

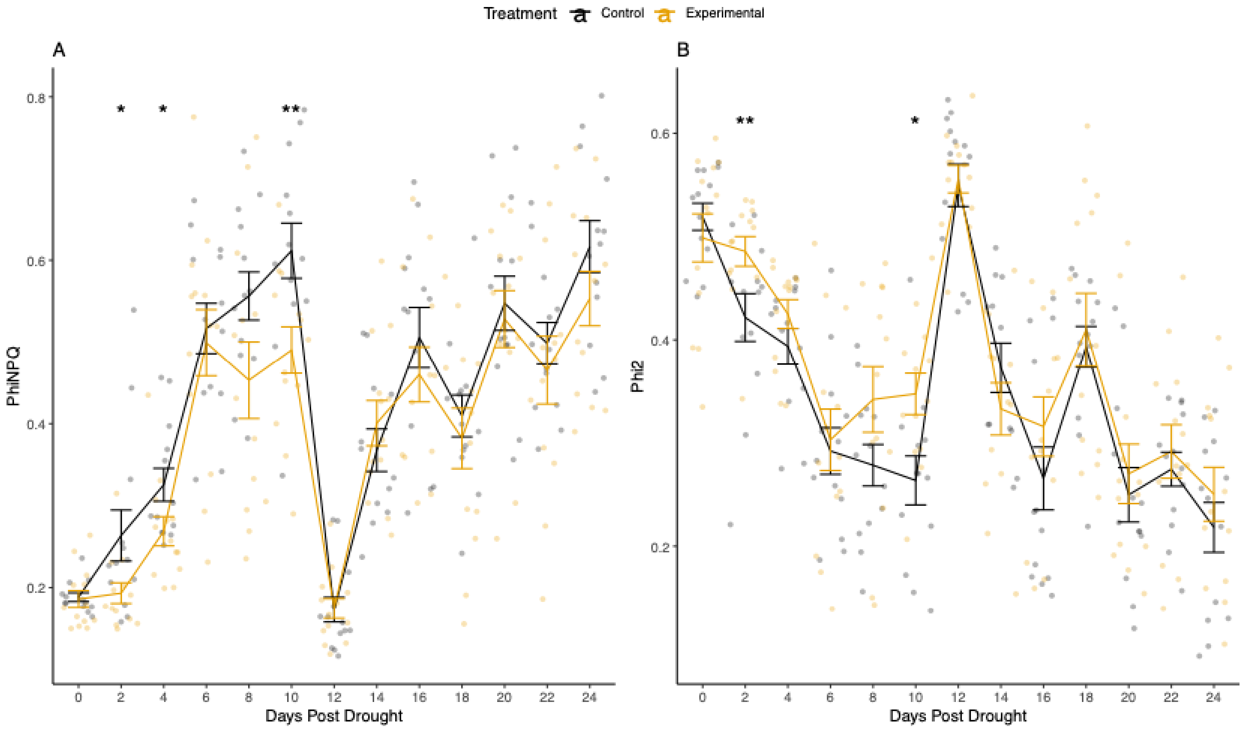


**Supplementary Figure 1:** Photosynthesis (Phi2 and PhinPQ) measurements across all sampling points. * indicates significance (wilcox adjusted p value < 0.05). Inoculated samples are colored as yellow and control samples are black. The line passes through the mean for a treatment at that timepoint and the whiskers represent +/- one standard error (SE) around the mean.

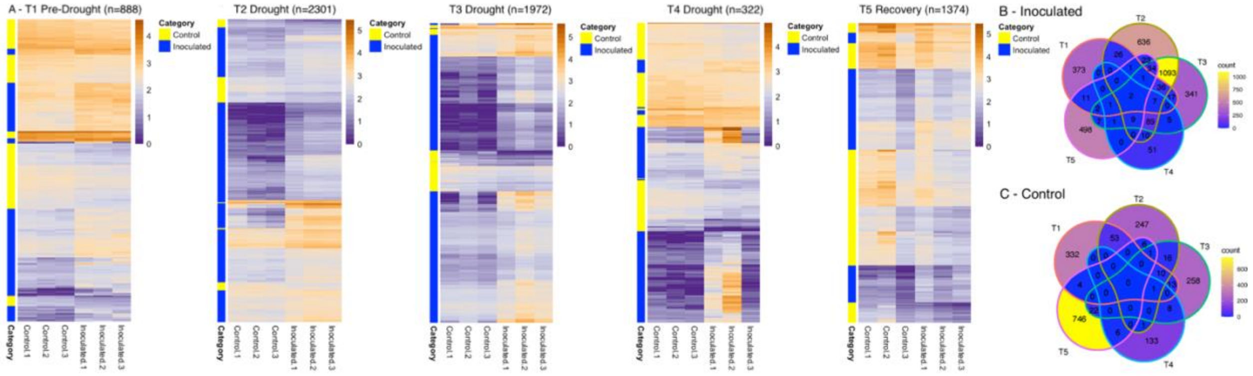


**Supplementary Figure 2: a,** Heatmaps showing differentially expressed soybean genes across all five sampling points. Purple indicates low expression while orange indicates high expression. **b,c** Venn diagrams showing overlap between differentially expressed genes across timepoints in inoculated and control treatments.

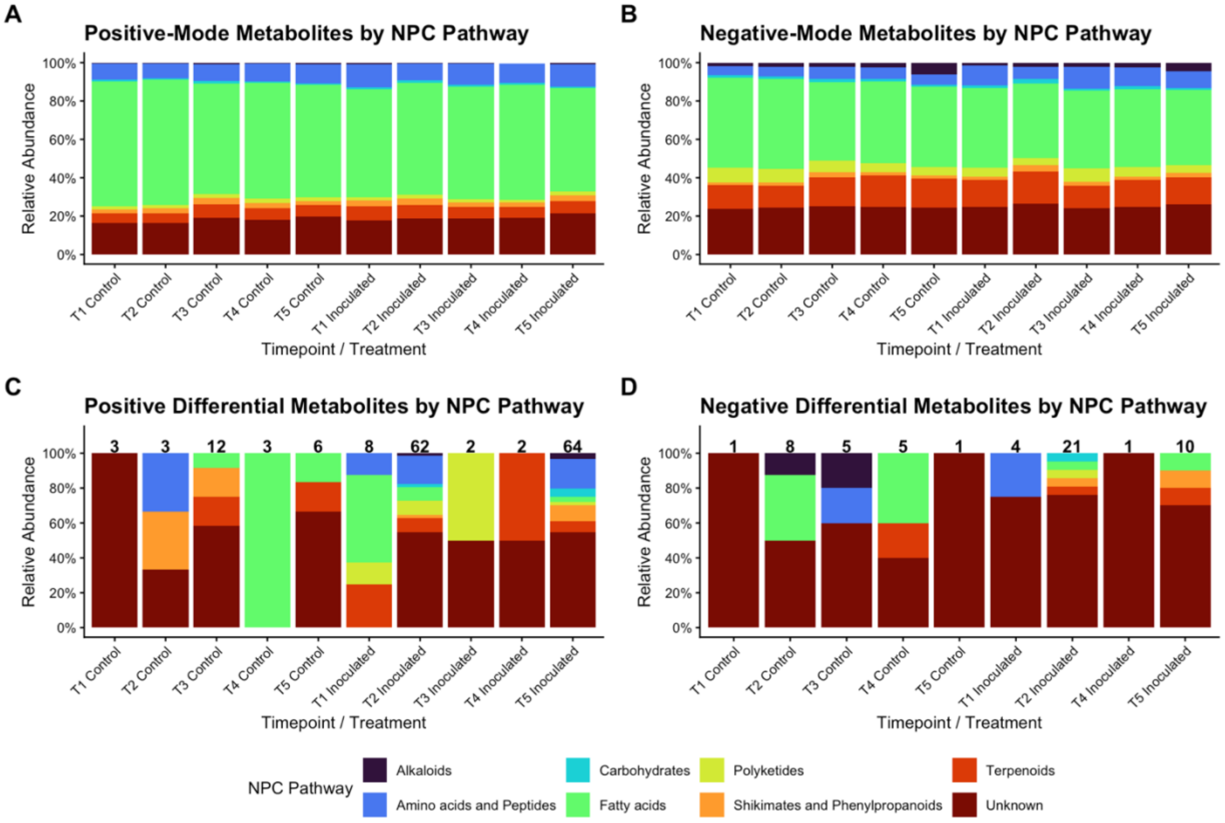



**Supplementary Figure 3:** Classes of metabolites detected with non-target metabolomics. Bars are colored by relative abundance of NPC pathways in **a,** all metabolites detected in positive mode, **b,** all metabolites detected in negative mode **c,** differentially abundant metabolites detected in positive mode, **c** differentially abundant metabolites detected in negative mode.

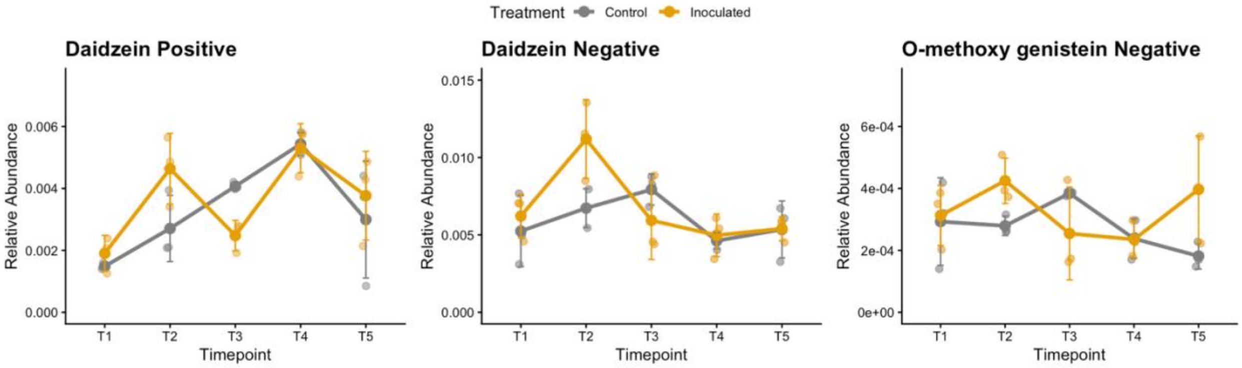



**Supplementary Figure 4:** Relative abundance of isoflavonoid signalling molecules in control and inoculated samples. Inoculated samples are colored as yellow and control samples are black. The line passes through the mean for a treatment at that timepoint and the whiskers represent +/- one standard error (SE) around the mean.

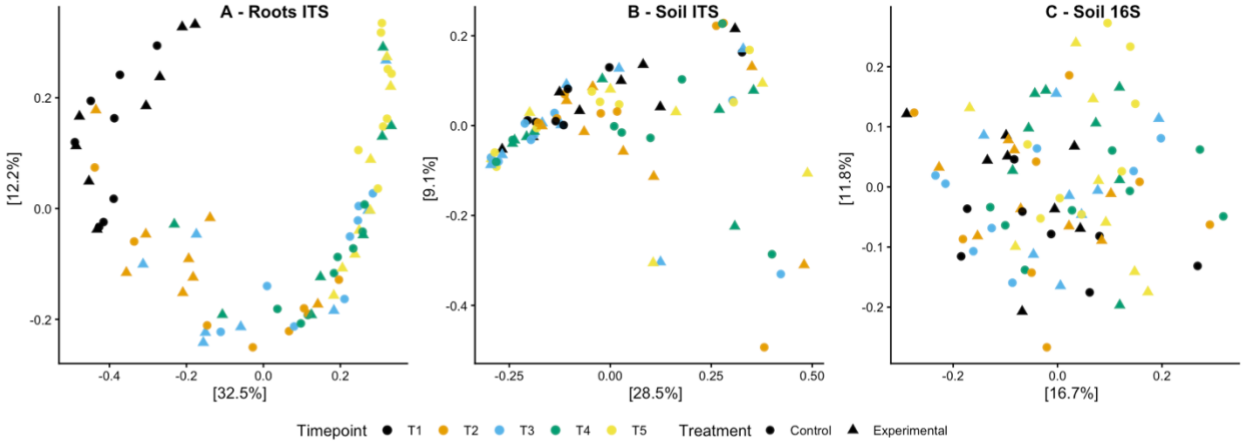


**Supplementary Figure 5**: PCoA ordinations of **a** root DNA ITS amplicon data **b** soil DNA ITS amplicon data and **c** soil DNA 16S amplicon data.

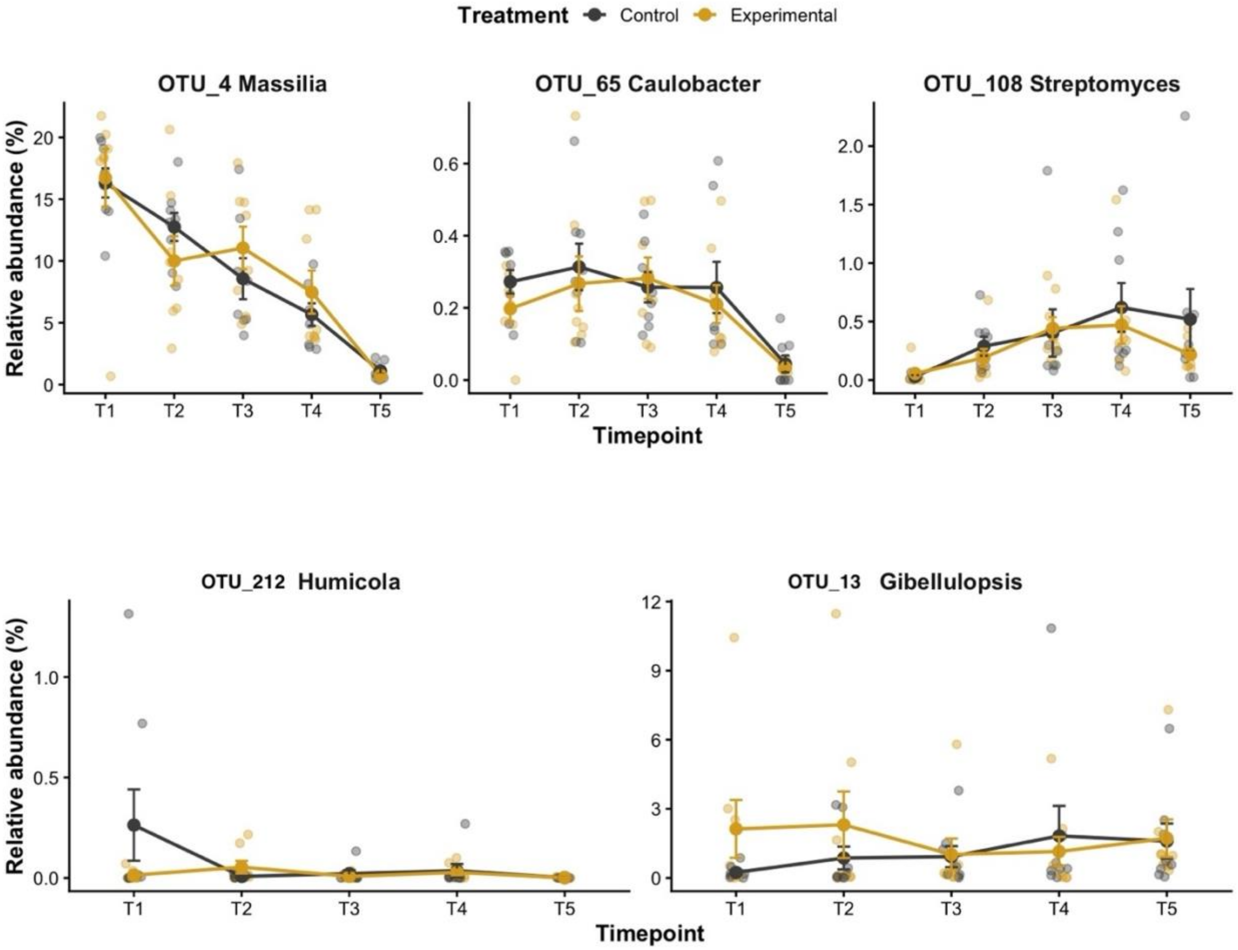


**Supplementary Figure 6:** Relative abundance of OTUs best matching inoculated hub taxa throughout the experiment. Inoculated samples are colored as yellow and control samples are black. The line passes through the mean for a treatment at that timepoint and the whiskers represent +/- one standard error (SE) around the mean.

### Supplementary Methods

#### *Microbial Isolation*

Throughout the 2018 growing season, bacteria and fungi were collected from soybean roots, stems, leaves, pods, and seeds. Soybean plants were collected from the Kellogg Biological Station from conventional, no-till and organically managed plots at the V2, R3, and R6 growth stage. Fungal endophytes were isolated from surface sterilized leaves and roots as previously described[1]. Briefly, leaves were sampled using a 6 mm hole punch; seven punches were taken from various leaves on each plant and the seven punches from each plant. Samples of approximately 1 cm pieces of fine roots were taken using flame sterilized scissors. Tissues were then surface sterilized by soaking in a mixture of .5% sodium hypochlorite and .1% tween 20 for 2 minutes, followed by 2 minutes in 70% ethanol, and a rinse with sterile distilled water. Surface sterilized tissues were placed on petri dishes containing 2% MEA amended with rifampicin and chloramphenicol to prevent bacterial growth (two pieces of plant tissue per plate). As fungi emerged from plant tissues, single isolates were transferred to fresh MEA plates. Each isolate was transferred three times to obtain a pure culture.To isolate endophytic bacteria, plant tissues were surface sterilized and processed as described above. Approximately 100 mg of surface sterilized plant tissue was then ground with a sterile micro pestle in eppendorf tubes containing .9 ml of sterile distilled water. Aboveground tissue samples were then serially diluted to a level of $10^{-5}$ or $10^{-6}$ and root samples were serially diluted to a level of $10^{-7}$ or $10^{-8}$ and 100 ul of each dilution was spread onto petri dishes containing R2A agar or King’s B agar. After two days of growth at room temperature, single colonies were picked and struck onto fresh plates. Colonies were chosen based on a selection of diverse macro morphologies.

DNA was extracted from fungal isolates by removing a small piece of fungal mycelium with flame-sterilized tweezers and placing the tissue into 20 ul of premade extraction solution (ES-100 mM Tris, 250 mM KCl, 10 mM disodium EDTA, adjusted to pH 9.5–10) in PCR tubes. This solution was then heat lysed by heating to 95c for 10 minutes. Following heat lysis, 60 uL of bovine serum albumin (BSA) was added. Two ul of this solution was then used as template in PCR reactions with the ITS 1F and LR3 primer set[2,3]. Bacterial 16S sequences from isolates were retrieved by colony PCR with 27F and 1492R primers on single colonies from each isolate[4]. Following PCR, amplification was assessed using gel electrophoresis, and samples which were successfully amplified were sanger sequenced with the forward primer at the MSU genomics core. Following sequencing, isolates were identified using the RDP classifier[5]. Culturing efforts resulted in 503 ITS sequenced fungi and 193 16S sequenced bacteria. ITS sequences are available on NCBI genbank under accession numbers MT557064-MT557566. Bacterial sequences are available under accession numbers MT653370-MT653562. Genbank accessions for hub taxa are available in Supplementary Table 1.
